# ImaRef: a Napari plugin for standardized anatomical reference frames in 3D and time-lapse microscopy

**DOI:** 10.64898/2026.12.26.776848

**Authors:** Clément Cazorla, Vincent Demont, Anne Pizzoccaro, Pascale Dufourcq, Christian Rouvière, David Sanchez, Julie Batut

## Abstract

Imaging in biology requires accounting for interindividual heterogeneity. Quantitative comparison of spatial information across developing specimens is complicated by differences in sample position, orientation and anatomy, especially in embryos. Taking these parameters into account, we present ImaRef, an open-source Napari plugin that allows users to generate a reliable and reproducible orthonormal coordinate system. ImaRef establishes standardized anatomical reference frames for 3D microscopy data without requiring image registration or forcing individual specimens to adopt a common geometry. This approach relies on users annotating reproducible anatomical landmarks that are used to fit an ellipsoid whose center and axes define an orthonormal coordinate system for each sample. Sensitivity analyses demonstrate the robustness of the resulting reference frame to landmark-placement variability and establish practical requirements for reliable annotation. ImaRef enables spatial comparison of embryos acquired at different orientations, developmental stage and with different microscopy systems, while preserving interindividual variability. We further demonstrate its applicability beyond the zebrafish olfactory system using Drosophila embryo time-lapse datasets. Therefore, ImaRef provides an accessible framework for comparative analysis of spatially resolved microscopy data from multiple samples and experimental conditions.

## Introduction

During embryogenesis, cells must adopt a specific position and morphology, in accordance with their identity, and coordinate with neighboring cells to form a functional organ. A key step in organ formation is the development of epithelia, ubiquitous tissues that perform essential structural and signalling functions. Indeed, the organization of cells into tubes, cavities and branched networks relies on epithelia, whose formation is essential for the development of tissue structures [32]. A central question in developmental biology is therefore to understand how individual cell behaviors are coordinated in space and time to generate reproducible tissue architecture. Multicellular rosettes provide a particularly relevant example of such collective organization since their formation and resolution contribute to epithelial remodeling by coordinating local cell and extracellular matrix (ECM) rearrangements and exchanges [22, 24]. Understanding these processes requires to quantitatively compare cell positions, tissue organization and cellular dynamics across independent specimens. Recent advances in 3D and time-lapse microscopy, including light-sheet [30] and confocal imaging, combined with computational image analysis and deep learning approaches [26], have enabled high resolution characterization of embryonic development across model organisms including zebrafish, mouse and Drosophila providing unprecedented insights into the dynamic cellular processes underlying embryonic development [15, 7, 33, 31, 13]. Developing specimens differ in size, morphology and development stage, while sample preparation and imaging introduce additional variations in position, orientation, spatial resolution and acquisition of geometry. Subsequently, equivalent biological structures mays occupy very different coordinates in independently acquired images, limiting direct comparison of spatial measurements and cell trajectories [19].

Common existing approaches for comparing spatial information across specimens relies, mostly, on registration. Registration methods estimate transformation between individual samples and a reference image or atlas to maximize their spatial correspondence with a predefined model [6, 27, 19, 15]. Although highly effective when anatomical alignment is the goal, such approaches are limited and, not necessarily the best when interindividual differences in tissue geometry are themselves biologically relevant. Enforcing spatial correspondence between specimens may reduce or eliminate precisely the anatomical variability that one aims to measure, and atlas-based approaches depend on the availability of an appropriate reference anatomy, which is often lacking for early developmental stages or dynamic remodeling structures.

Among existing approaches, image registration is the closest methodological solution to the problem addressed here, as it also aims to make spatial information comparable across specimens. However, conventional registration estimates a transformation between a sample and a reference image in order to increase their spatial correspondence. Our objective is different. We sought to standardize the position and orientation of independent embryos without forcing their anatomical structures to coincide, since interindividual spatial differences may themselves be biologically relevant. ImaRef therefore establishes an anatomically defined coordinate system independently for each specimen, allowing spatial measurements to be compared across embryos while retaining their individual geometry.

Here, rather than registering individual embryos onto a reference specimen, we sought to standardize their position and orientation while preserving their individual geometry. We therefore developed ImaRef (Imaging Reference Frame), an open-source Napari plugin [8] that establishes an anatomically defined orthonormal coordinated system independently for each specimen. Users identify reproducible anatomical landmarks that are used to fit an ellipsoid whose center and principal axes define the local reference frame [28]. Spatial measurement can subsequently be expressed within this standardized coordinated system, enabling comparison across specimens without requiring their anatomical structures to fully coincide. We initially developed ImaRef to study the development of the zebrafish olfactory epithelium, in which olfactory cells emerge from precursors around the developing forebrain as early as 12 hours post-fertilization (hpf) and progressively organize into epithelial cells clusters at 24 hpf [21, 2, 1, 3, 34]. We assessed the robustness of the reference frame through sensitivity analyses of landmark-placement variability and determine practical requirements for reliable annotation. We then demonstrate its use for comparing embryos acquired with different orientations, developmental stages and microscopy systems. Finally, using time-lapse datasets of developing Drosophila embryos, we show that a specimen-specific 3D ImaRef transformation can be applied to time-resolved cell trajectories, extending the approach beyond the zebrafish olfactory organ and enabling dynamic spatial information to be compared within a common anatomical coordinate system, thereby improving spatial standardization in developmental imaging and facilitating comparative analyses across samples and various experimental conditions.

## Results

### Ellipsoidal fitting as a principle for generating a standardized orthonormal coordinate system

To generate a comparable reference frame across embryos, the orientation of all 3 spatial axes must be defined independently of sample positioning during image acquisition. To this end, users need to place a set of anatomical landmarks (see Fig. 1 C) that are easily identified in each zebrafish olfactive organ (see Fig. 1 A). These landmarks are used to fit an ellipsoid whose center and principal axes define the reference coordinate system (see Fig. 1 B).

**Figure 1:**
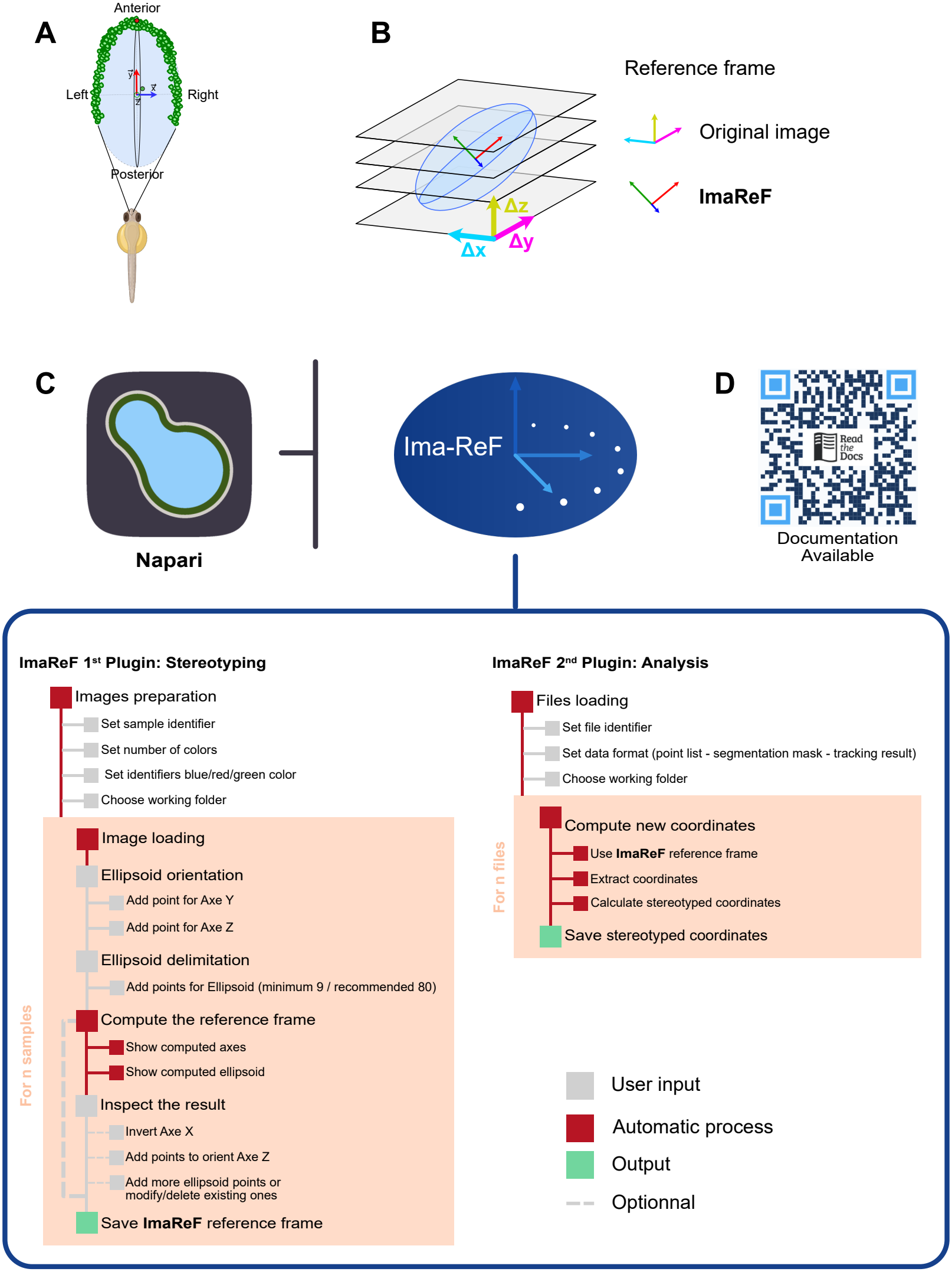
Overview of the method. **(A)** A schematic overview of the organ of interest, the olfactory placode, with a dorsal view in a zebrafish embryo at 48 hpf. The olfactory cells are shown in green, whilst the forebrain (telencephalon) is represented by a blue oval in the form of an ellipsoid. The green and red dots correspond to the first two manually placed points used to initialize the processing pipeline described in (C). **(B)** Schematic illustration of an ellipsoid fitted to the olfactory placode in a 3D microscopy image. This ellipsoid serves to define a local orthonormal coordinate system within the organ. **(C)** Step-by-step overview of the ImaRef Napari plugin pipeline, which fits the ellipsoid and computes the coordinate frame. A secondary plugin is then used to transform any spatial coordinates into this standardized reference system.

The center of the ellipsoid defines the origin of the coordinate system. Then, its principal axes are used to establish the orientation of the orthonormal frame, we respectively set them as 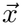, 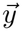 and 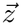 vectors. Vector 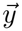 is carried by the major axis of the ellipsoid and oriented towards the anterior part of the embryo. The vector 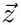 is aligned with the major axis of the ellipsoid and oriented towards the anterior part of the embryo. The vector 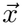 is derived from 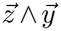, where ∧ represents the vector product such that:

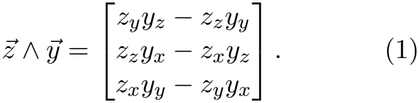

where

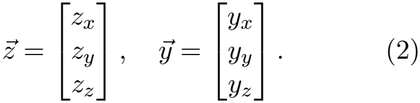

This procedure defines both the origin and the orientation of the coordinate system, allowing spatial positions to be expressed relative to the anatomy of each specimen rather than to the original image coordinates. In contrast to approaches based on a single reference point, the resulting frame also distinguishes the anterior, posterior, dorsal and lateral directions. Spatial measurements such as cell positions or trajectories can therefore be expressed within the same anatomical coordinate system across independent samples.

### Developing a Napari plugin: ImaRef

We implemented ImaRef as a Napari plugin to provide direct interaction with 3D microscopy images and facilitate manual landmark annotation (Fig. 1C). Furthermore, its Python implementation enables integration with widely used languages in scientific imaging [11] and analysis libraries [29, 14], facilitates further customization and specific development.

An online documentation provides instructions for installation and use of the plugin, including the creation of a desktop launcher and the transformation of spatial coordinates into the ImaRef reference frame using a documented [Jupyter Notebook](https://github.com/koopa31/napari-ImaRef/blob/main/Transform_coordinates.ipynb). Landmarks placement is guided directly through the plugin interface. The users can annotate individual points and/or draw lines to facilitate the placement of multiple landmarks. Fig. 1 shows an overview of the complete workflow. The Python implementation for the source code is described below.

### Robustness assessment

In this section, we present the results of the numerical experiments detailed in the Validation section. Briefly, 10,000 Monte Carlo simulations were performed for each point-placement error level, and an additional 400,000 simulations were used to assess the combined effect of placement error and the number of annotated points. For this analysis, we used 3D confocal images of zebrafish olfactory organ at 36 hpf (Fig. 2 A), obtained from (*Tg(−8.0cldnb:lynGFP)zf106*) transgenic embryos [12] with labeled membranes, including those of the forebrain (telencephalon), combined with the newly generated *Tg(−8.4neurog1:nlsEOS)* line labelling early olfactory cell nuclei.

**Figure 2:**
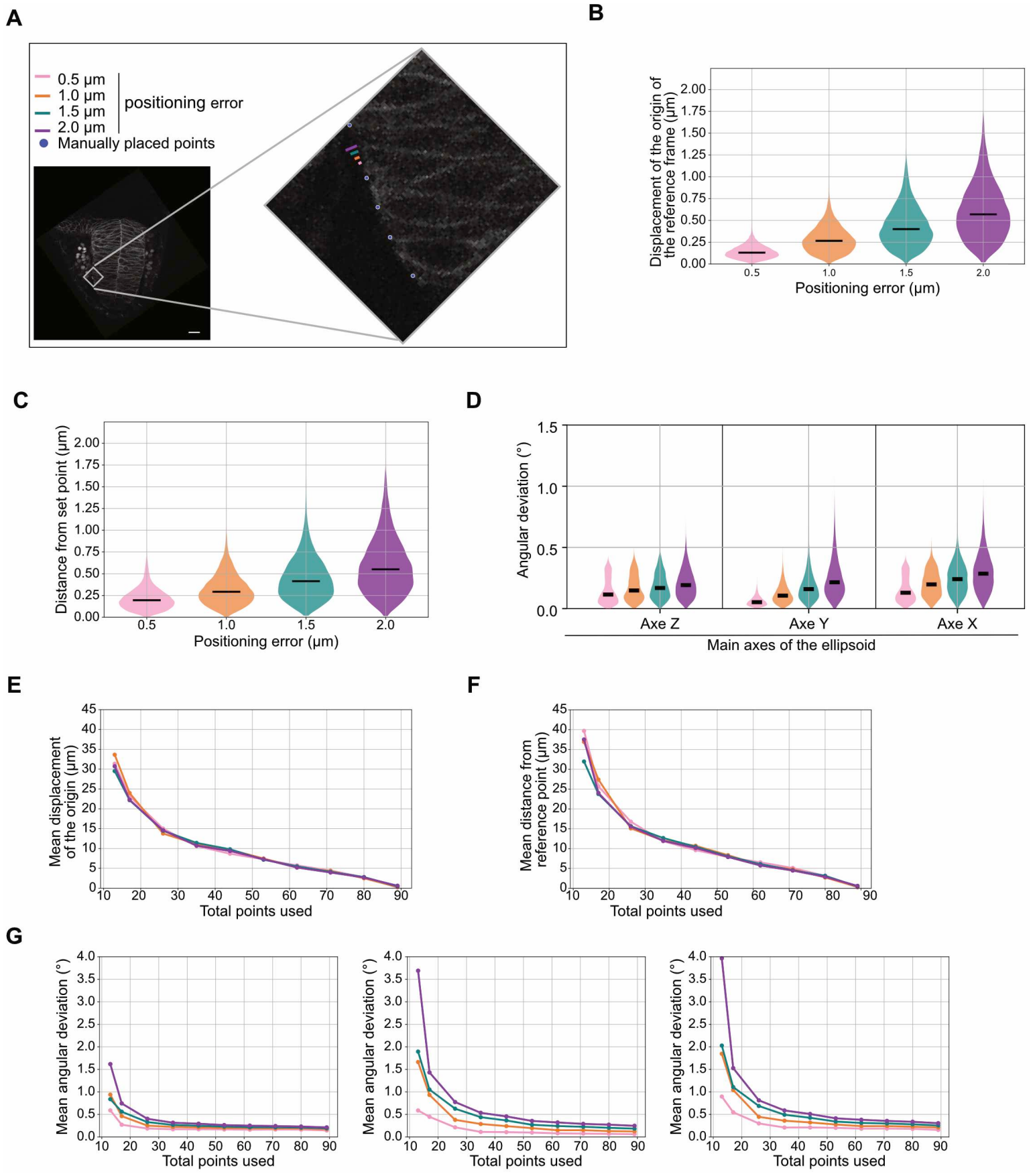
Impact of the placement noise and of the number of placed points on the robustness of the method. **(A)** This image depicts a slice of a 3D acquisition of a zebrafish olfactory organ imaged at 36 hpf, using a *Tg(−8.0cldnb:lynGFP)*; *Tg(−8.4neurog1:nlsEOS)* transgenic lines. This XY slice shows the telencephalon (membrane) and the olfactory cells (nuclei), with the boundary of the telencephalon marked; the white square represents the enlarged area on the right, showing points manually placed along the boundary of the telencephalon (dark blue circles). Four reference segments, corresponding to distances of 0.5, 1.0, 1.5, and 2.0 µm, are displayed next to the points and are colored pink, orange, green and purple respectively. These distances represent the placement errors(or perturbation levels) evaluated in the results section. **(B)** Displacement of the orthonormal frame origin after several perturbations levels. **(C)** Displacement of the reference point after several perturbation levels. **(D)** Deviation of the orthonormal frame three axes after several perturbation levels. **(E)** Mean displacement of the orthonormal frame origin after several perturbation levels regarding the number of placed points. **(F)** Mean displacement of the reference point after several perturbation levels regarding the number of placed points. **(G)** Mean deviation of the orthonormal frame three axes after several perturbation levels regarding the number of placed points.

An expert manually placed as many points as possible (**89 points**) around the telencephalon perimeter, precisely at the interface between the telencephalon and the olfactory epithelium to establish a robust reference frame for the sensitivity study. This set was used as the reference configuration for the sensitivity analysis. We defined 5 µm as a biologically relevant threshold, corresponding approximately to half the diameter of an olfactory cell nucleus in these images. Displacements exceeding this threshold could compromise the spatial assignment of neighboring cells in downstream biological analyses. The positioning errors rather than differences between experimental groups robustness were then assessed from the Monte Carlo error distributions and to this predefined 5 µm biological threshold.

We first examined the effect of landmark-positioning noise on the computed reference frame by introducing perturbations ranging from 0.5 to 2.0 µm in steps of 0.5 µm (Fig. 2 A). Given the spatial resolution of the images, this range already covers substantial point-placement errors, particularly at 1.5–2.0 µm, with the upper end of this range representing a substantial displacement relative to the annotated anatomical boundary. Overall, our results suggest that the orthonormal frame remains relatively stable despite increasing noise levels (Figure 2, the evaluation metrics for which are described in the section Evaluation Metrics). The distributions of angular deviations remained narrow across the tested point-placement error levels. The median displacement of both the reference-frame origin (Fig. 2B) and the reference point (Fig. 2C) remained below the predefined 5 *µ*m threshold for all tested point-placement error levels. As expected, positional variability increased with perturbation amplitude, as illustrated by the increasing spatial spread of perturbed positions provided in Supplementary Fig. 1, where the smallest enclosing sphere around all perturbed centroid positions is shown for each tested noise level. As expected, the size of this bounding sphere increases with the perturbation amplitude, growing from a compact cluster of perturbed points at 0.5 *µ*m noise to a markedly wider spatial spread at 2.0 *µ*m noise. Therefore, with the complete set of 89 landmarks, the ImaRef reference frame remains stable over the range of simulated placement errors tested here.

We next assessed how the number of landmarks affects this robustness by varying points from 15% to 100% of the complete set (i.e., 13 to 89 points) at each point-placement level error (0.5 to 2.0 *µ*m). Increasing the number of landmarks progressively reduced all three error metrics (Fig. 2 E, F and G). When using only 15% of the points (i.e., 13 points), reference-point displacement reached values of up to approximately 40 µm, far exceeding the nucleus size threshold (Fig. 2 F). In contrast, from approximately 70 landmarks onwards, the mean reference-point displacement remained below 5 *µ*m across all tested perturbations levels, regardless of the introduced noise (Fig. 2 F). Therefore, these results provide a practical recommendation of annotating approximately 70 points to ensure a robust and biologically meaningful frame under the conditions tested here.

The 95% confidence intervals (CIs) of the mean errors were narrow across the simulated conditions (Table 1) with maximum CI widths of 0.6161 µm for origin displacement, 2.0753 µm for reference-point displacement and 0.9937° for angular deviation. As expected, the widest intervals were generally observed under challenging conditions, combining fewer landmarks with larger placement errors (Fig. 2). These CIs indicate that the mean errors were estimated with good precision across the Monte Carlo simulations, whereas the magnitude of the errors themselves determines whether the resulting reference frame remains within the predefined biological threshold.

**Table 1:**
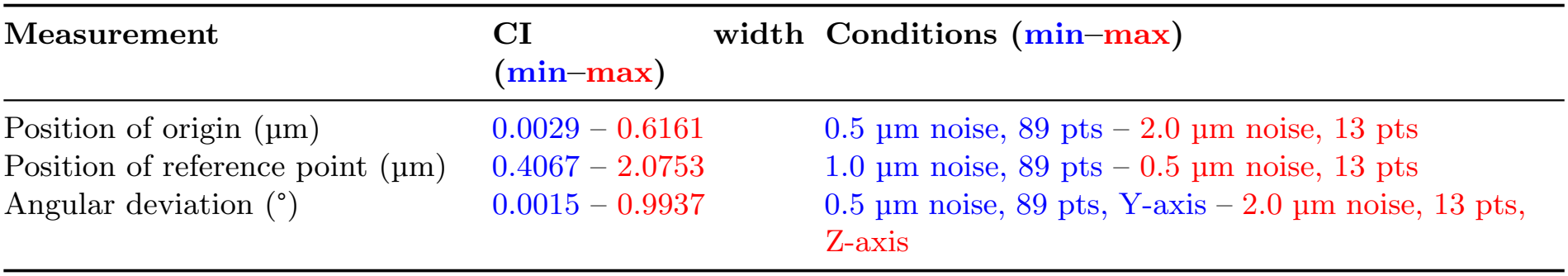
Extreme values of 95% confidence interval (CI) widths for all experiments, grouped by type of measurement.

| **Measurement** | **CI width (min–max)** | **Conditions (min–max)** |
|---|---|---|
| Position of origin (µm) | 0.0029 – 0.6161 | 0.5 µm noise, 89 pts – 2.0 µm noise, 13 pts |
| Position of reference point (µm) | 0.4067 – 2.0753 | 1.0 µm noise, 89 pts – 0.5 µm noise, 13 pts |
| Angular deviation (°) | 0.0015 – 0.9937 | 0.5 µm noise, 89 pts, Y-axis – 2.0 µm noise, 13 pts, Z-axis |

Finally, we assessed the robustness of our method when the optional correction of 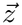 deviation is not computed (Supplementary Fig. 2). The displacement of both the ellipsoid centroid (Fig. 2 A) and a point placed at a random cell centroid around the telencephalon (Fig. 2 B) reveal a twofold increase in errors. This is also observed for the angular deviation of Z and X axes, but not for the Y-axis which remains stable (Fig. 2 C). These results indicate that landmark-placement variability primarily affects the orientation of the two minor axes of the ellipsoid, suggesting that variability in placement without subsequent correction results in substantial rotational freedom of the ellipsoid around the Y-axis. Increasing the number of landmarks used for ellipsoid fitting, progressively reduced these errors as illustrated in Fig. 2D-E-F, with at least 70 points required. Overall, these results indicate that the 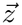-axis correction is not strictly necessary. However, omitting it demands a larger number of landmarks to accurately fit the ellipsoid.

Altogether, these analyses show that the computed orthonormal frame remains stable under controlled levels of landmark-placement variability and provide practical guidance for manual annotation. Under the conditions tested here, approximately 70 landmarks were sufficient to maintain positional errors below the predefined 5 µm biological threshold. Once established, the ImaRef reference frame can be used to express cell-centroid coordinates and other spatial measurements within a common anatomical coordinate system.

### 3D comparison of embryos in the ImaRef coordinate system

We next asked whether the ImaRef transformation could also be applied to complete image volumes, allowing samples acquired with different positions and orientations to be visualized within the same anatomical coordinate system. For each embryo, the original image and its associated placode segmentation were transformed using the corresponding ImaRef reference frame. An offset was added along each dimension to accommodate coordinates that would otherwise be negative in the reconstructed image space.

The three embryos shown in Fig. 3A were acquired with different positions and orientations, as also reflected by the corresponding olfactory placode segmentations. Therefore, direct superposition of the original datasets provides little meaningful spatial correspondence. However, after transformation into their respective ImaRef coordinate systems, both the images and segmentation masks are displayed in a common anatomical orientation (Fig. 3B). Therefore, the transformed placode segmentations can be visualized together within the same anatomical coordinate system. Importantly, this superposition is not intended to register the placodes or force them to overlap, but rather to remove differences arising from sample position and orientation, allowing inter-embryo differences in placode position and morphology to be directly visualized and compared.

**Figure 3:**
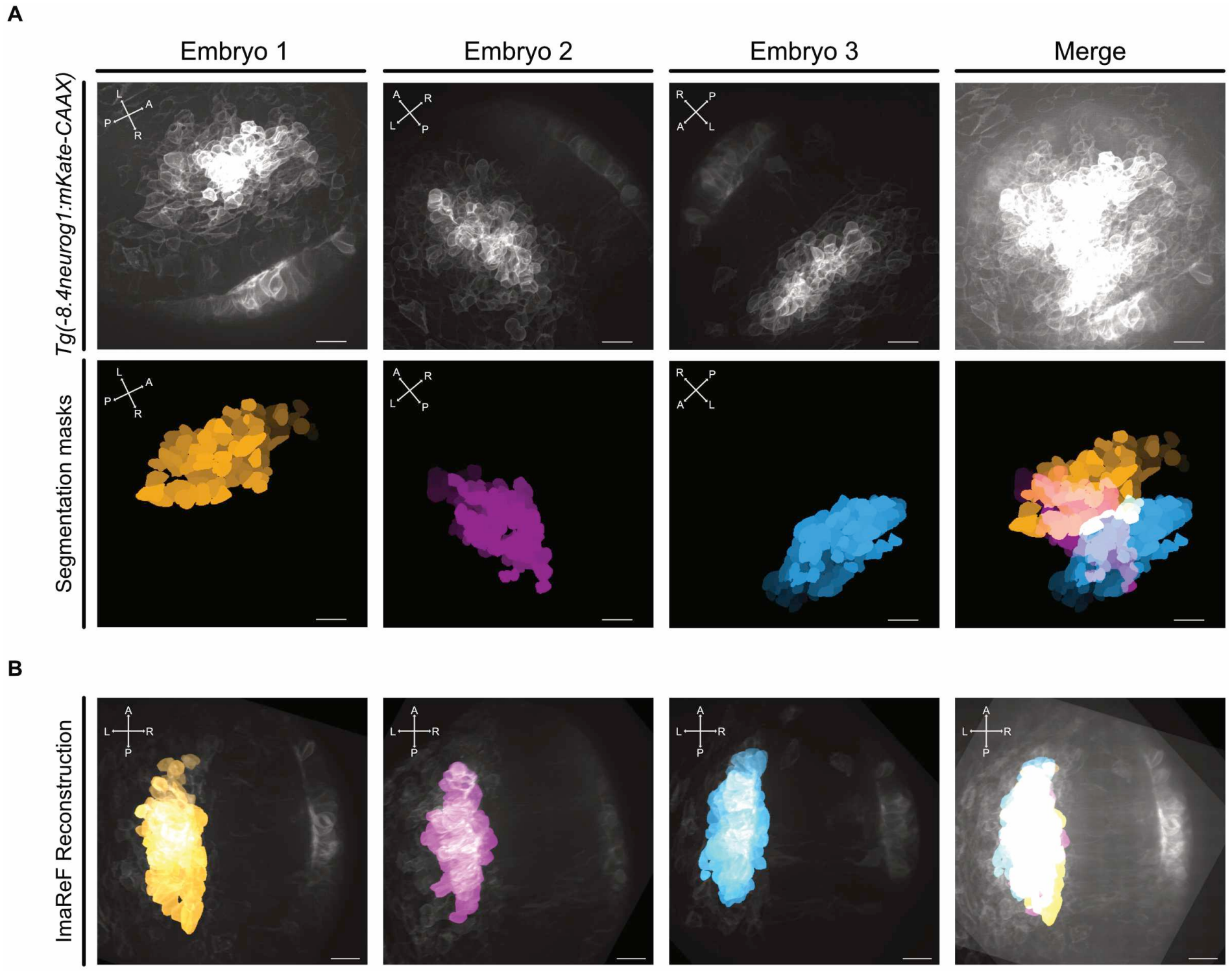
Different embryos align with each other using ImaRef reference frame. Original image orientations compared with the common orientation obtained using ImaRef. **(A)** Left olfactory placodes from three 16 hpf embryos of the *Tg(−8.4neurog1)* transgenic line are displayed as 3D views in Napari in their original acquisition orientations (top). Olfactory cells were segmented using Cellpose-SAM [23] and manually filtered; the corresponding segmentation masks are shown below, using a distinct color for each embryo. The rightmost column shows the superposition of the three samples and their segmentation masks before realignment. **(B)** The corresponding images and segmentation masks after reconstruction in their respective ImaRef reference frames, resulting in a common anatomical orientation. The rightmost panel shows the three realigned segmentation masks superimposed on the reconstructed image of embryo 1.

### Cell coordinate computation and comparison

The ImaRef Napari plugin also enables spatial coordinates defined in the original image space to be transformed into the ImaRef reference frame. To illustrate this functionality, we compared three geometrically defined positions between two embryos. To identify these positions (Anterior, Middle, and Posterior) independently of manual point selection, we applied a geometric analysis based on Principal Component Analysis (PCA). First, the olfactory placode was segmented and binarised to isolate the complete placodal volume. We then extracted the set of foreground voxel coordinates 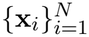, with **x**_*i*_ ∈ ℝ^3^, from the binary mask. Applying PCA to these coordinates provides a set of orthonormal eigenvectors **u**_1_, **u**_2_, **u**_3_, where **u**_1_ corresponds to the principal axis of the tissue. To determine the two extremities along this axis, all coordinates were projected onto **u**_1_ and the two extremes positions were selected:

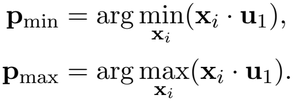

The third point, corresponding to the centroid **c** of the placodal volume, was computed as the mean of all placodal voxels:

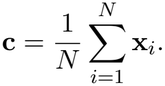

These three geometrically defined positions were identified independently in each embryo before transformation and subsequently expressed in their respective ImaRef reference frames (Fig. 4A). Because the embryos differed in position and orientation during acquisition, the coordinates of corresponding anatomical positions differed substantially in the original image spaces. After transformation with ImaRef, these positions were expressed within a common anatomical coordinate system, enabling their direct cross-sample comparison (Fig. 4B). The reduced Euclidean distances between corresponding points after transformation further illustrate the improved spatial correspondence between embryos.

**Figure 4:**
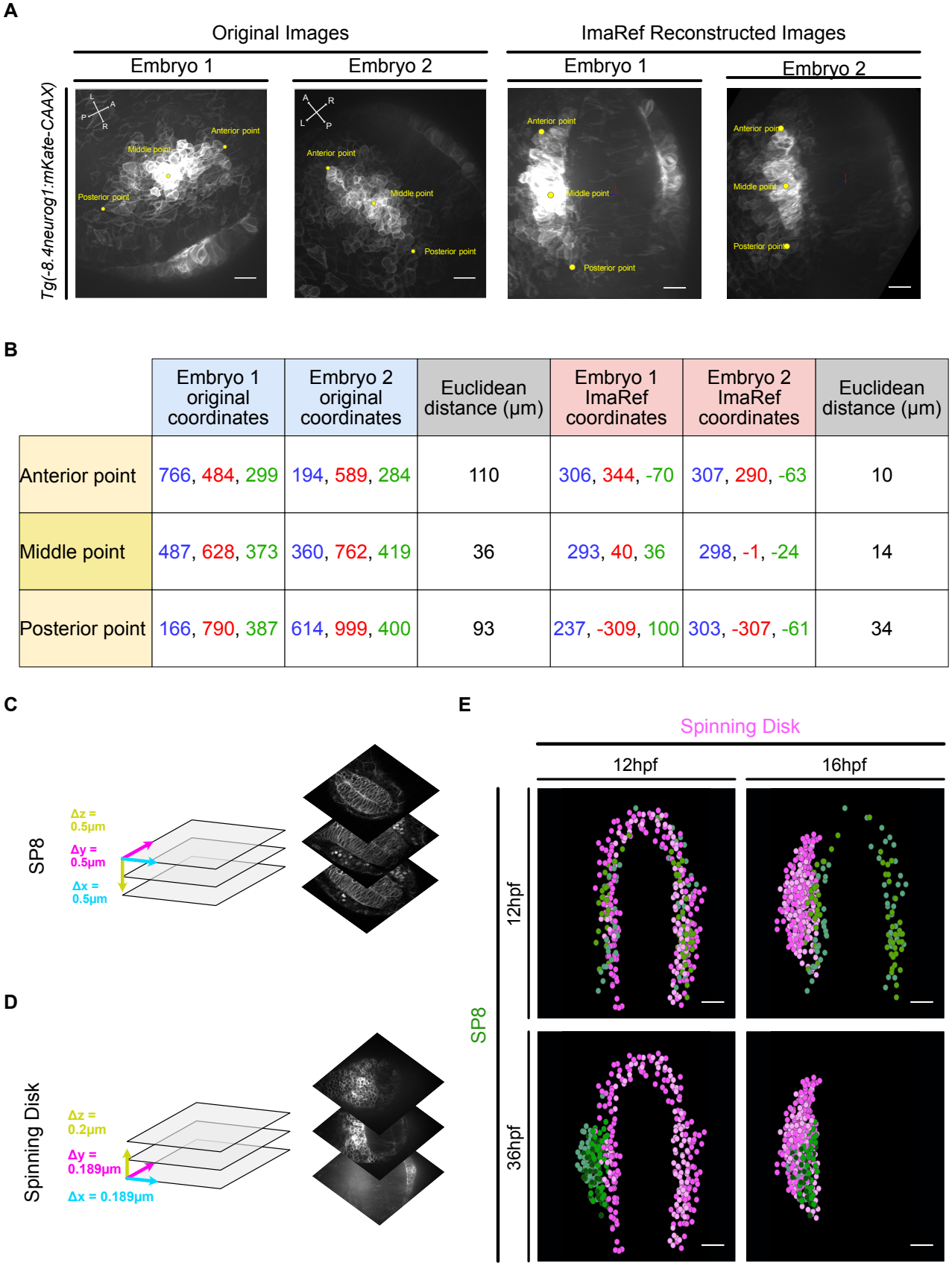
Cell coordinate computation and embryo comparison across microscopy systems using ImaRef. **(A)** Two embryos from the *Tg(−8.4neurog1:mKate2-CAAX)* transgenic line, labelling the membranes of *neurog1+* cells, shown before and after transformation into the ImaRef reference frame. Three user-defined points, corresponding here to anterior, middle and posterior cell positions, are shown in yellow. **(B)** Coordinates of the three points in the original image space and after transformation into the ImaRef orthonormal reference frame for both embryos. Euclidean distances (in µm) between corresponding points are reported before and after transformation. Distance calculations account for voxel resolution in all three dimensions and provide a measure of the spatial variability between embryos. **(C– D)** Embryos acquired using a Leica SP8 confocal microscope **(C)** and a Leica spinning-disk microscope **(D)** before transformation. **(E)** Embryos transformed into the common ImaRef coordinate system and displayed with the same anatomical orientation.

We then calculated the Euclidean distance between corresponding positions in the two embryos, accounting for voxel anisotropy. The anterior, middle and posterior positions were separated by 10, 14 and 34 µm, respectively, since ImaRef does not aim to make corresponding positions from different embryos coincide. Rather, they illustrate how spatial differences between anatomically corresponding positions can be quantified within a standardized coordinate system while preserving interindividual biological variability.

### Application across different imaging systems

We next investigated whether the same reference-frame procedure could be applied to images acquired using different microscopy systems. We used 3D images of the olfactory placode acquired under different imaging conditions. We used 3D images of the zebrafish embryos olfactory placode acquired with a Leica SP8 confocal microscope and a Leica spinning-disk system (respectively Figure 4C-D). The datasets differed in spatial resolution and image orientation. In particular, acquisition with the inverted SP8 configuration resulted in a vertical inversion relative to the spinning-disk images, which was taken into account when defining the anatomical orientation of the reference frame. Differences in spatial sampling may also affect manual landmark placement, since a given displacement in pixels corresponds to different physical distances depending on voxel dimensions.

After transformation into their respective ImaRef coordinate systems, embryos acquired using either microscopy systems could be displayed in the same anatomical orientation (Fig. 4E). These results show that ImaRef procedure can accommodate datasets with different voxel resolutions and different image orientations, as long as the anatomical landmarks required to define the reference frame are identified.

### Application to Drosophila embryos and cross-specimen comparison of cell trajectories

To assess whether the geometric framework underlying ImaRef could be applied beyond the zebrafish olfactory system, we analyzed the two 3D time-lapse sequences of the Fluo-N3DL-DRO dataset from the Cell Tracking Challenge [20]. These recordings of developing *Drosophila melanogaster* embryos were acquired using SiMView light-sheet microscopy [4] (see details in Methods). For both sequences, the reference frame was defined at the same time point (t049), shown in their original positions and orientations in Fig. 5A-B.

**Figure 5:**
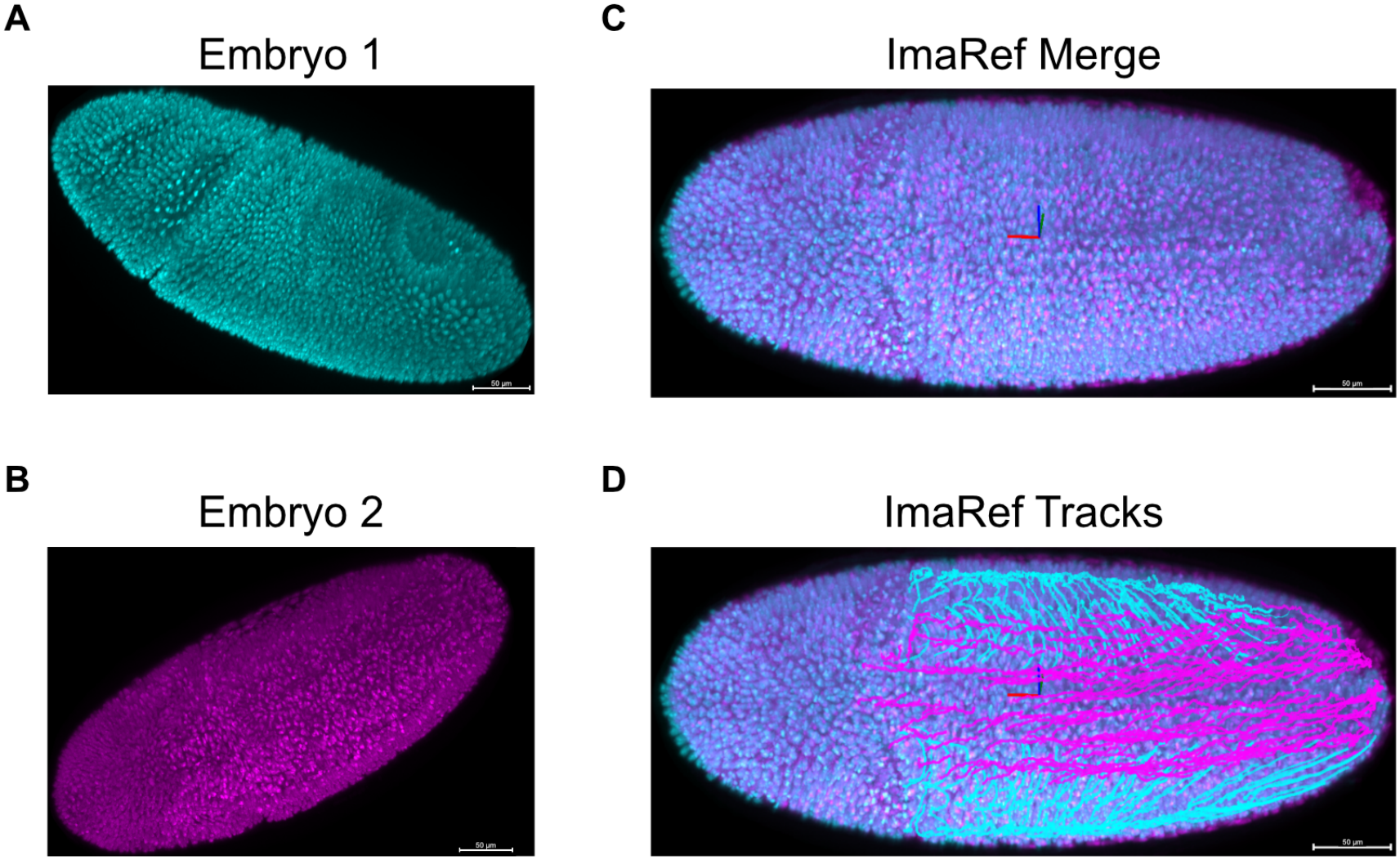
Registration of *Drosophila melanogaster* embryos and cell trajectories in a common ImaRef coordinate system. **(A,B)** Embryos 1 **(A)** and 2 **(B)** of the Fluo-N3DL-DRO dataset at time point t049, shown in their original positions and orientations. **(C)** Superposition of the two embryos after transformation into their respective ImaRef coordinate systems, with the common orthonormal reference frame shown at the center. **(D)** Cell trajectories from t000 to t049 for sequence 01 (cyan) and sequence 02 (magenta), transformed into the common ImaRef coordinate system and overlaid on the corresponding embryos at t049. The common reference frame enables cell trajectories from independent embryos to be visualized and compared within the same anatomical coordinate system. Embryos are oriented to have their anterior side on the left and their posterior side on the right. A dorsal **(A)** and a ventral **(B)** views are shown. The scale bars represent 50*µ*m.

For each embryo, landmarks were placed along the embryo surface and used to fit an ellipsoid. Despite the morphological differences between the *Drosophila* embryo and the zebrafish telencephalon, both structures could be approximated by an ellipsoidal model from which an anatomical oriented orthonormal reference frame could be constructed. The major axis of the fitted ellipsoid defined the anteroposterior axis, whose orientation was assigned using anatomical information, while the remaining axes were oriented using additional anatomical landmarks.

The two embryos, initially acquired at different positions and orientations, were then transformed into their respective ImaRef coordinate systems, and visualized within a common anatomical reference frame (Fig. 5C). We next used the cell trajectories provided in the silver-standard ground truth (sGT) of the Cell Tracking Challenge. In this dataset, only cells contributing to the developing nervous system are tracked. Trajectories spanning t000 to t049 were transformed using the same ImaRef transformation as their corresponding embryos and could therefore be visualized together within a common anatomical coordinate system (Fig. 5D).

Interestingly, the two embryos exhibit distinct spatial patterns of cell trajectories despite being observed at the same developmental time point (Fig. 5D). Expressing these trajectories in a shared anatomical reference frame removes differences arising from specimen position and orientation, thereby facilitating direct comparison of their spatial organization while preserving interindividual differences. This application illustrates that ImaRef can be used not only for static spatial measurements, but also to express time-resolved cell trajectories within a common anatomical coordinate system.

## Discussion

In this study, we developed ImaRef, a Napari plugin that enables the creation of a standardized anatomical reference frame for 3D microscopy images. The resulting coordinate system facilitates direct comparison of spatial information, such as cell positions or trajectories, across specimens acquired with different orientations and imaging modalities. We further show that the same geometric framework can be applied to a second biological system, the Drosophila embryo, and to 3D time-lapse data.

However, a limitation of the method lies in the biological and technical variability between samples. Different labeling strategies, including the use of transgenic lines, may highlight different anatomical structures and therefore affect the ease and precision with which landmarks can be identified. This variability requires user supervision and may increase manual annotation time. Differences in spatial sampling can also affect landmark-placement precision, as coarser voxel dimensions increase the physical displacement associated with a given pixel-level annotation error. Particular care is additionally required during the z-axis orientation correction, for which the reference points should be positioned sufficiently far from the ellipsoid origin to provide a reliable orientation constraint.

Image registration [6, 27] is the approach most closely related to ImaRef, as both aim to make spatial information comparable across specimens. However, the two methods address different objectives. Registration methods estimate a transformation between a specimen and a reference in order to increase their spatial correspondence, whereas ImaRef assigns each specimen an anatomically defined coordinate system independently. ImaRef therefore does not aim to make anatomical structures from different specimens coincide. Instead, it removes differences arising from sample position and orientation while retaining interindividual anatomical differences that may themselves be biologically relevant.

This distinction is particularly relevant when interindividual spatial variability is itself of interest, as in our application to the developing zebrafish olfactory placode. In addition, no detailed reference atlas is currently available for this structure. Atlas construction and atlas-based registration would require the definition of a reference anatomy, whereas ImaRef enables spatial measurements to be compared without assuming that independent specimens should conform to the same geometry. Therefore, ImaRef provides a complementary approach to image registration when the objective is to compare spatial information while preserving interindividual variability.

Although ImaRef was initially developed for the zebrafish olfactory organ, the geometric principle underlying the method is not intrinsically specific to this structure. Our application to Drosophila embryos shows that the approach can be transferred to a second biological system, provided that the structure can be approximated by an ellipsoid and that reproducible anatomical landmarks can be identified to orient the coordinate system. Further validation will nevertheless be required to determine its applicability to biological structures with different geometry and imaging characteristics. An important geometric limitation of ImaRef is that the methods rely on the ability to approximate the analyzed structure with an ellipsoid model and to identify reproducible anatomical landmarks that unambiguously define its orientation. Structures with highly irregular geometries or lacking stable anatomical axes may therefore require adaptations of the framework or alternative geometric models.

A possible future development would be to automate landmark detection. The current workflow relies on manual annotation, which provides flexibility but also introduces user dependence and limits throughput. Automated or semi-automated landmark detection could improve processing speed and reproducibility. ImaRef can be used to address several types of spatial analysis, including mapping the relative positions of structures across different biological specimens, defining standardized anatomical regions, and expressing cell-tracking data within a common coordinate system to facilitate comparison of cellular dynamics across samples. More generally, ImaRef provides a framework for comparing spatial measurements between different individuals while retaining the anatomical differences that distinguish them.

In conclusion, ImaRef provides an accessible framework for establishing anatomically defined reference systems in 3D microscopy. Its integration into the Napari ecosystem and limited computational requirements facilitate its use for comparative analysis of datasets acquired under different conditions. Rather than forcing individual specimen to conform to a common geometry, ImaRef provides a shared anatomical coordinate system in which spatial measurements can be quantitatively compared while preserving interindividual variability.

## Methods

### Experimental model and imaging details

All zebrafish and embryos were handled according to relevant national and international guidelines. French veterinary services and the local ethical committee approved the protocols used in this study, with approval ID: E31555011 and APAFIS #58128-2025070811126104 v10. All work carried out with zebrafish has been strictly in accordance with the European Animal Protection Directive (2010/63/EU), the European Convention for the Protection of Vertebrate Animals, and national and local legislation. Fish were maintained at the CBI zebrafish facility in accordance with the rules and protocols in place. Transgenic zebrafish lines carrying a gene construct for the expression of a fluorescent protein were used for this study, (*Tg(−8.0cldnb:lynGFP)zf106*) transgenic line [12], (*Tg(−8.4neurog1:mkate2-CAAX)sk100*) transgenic line [17] and *Tg(−8.4neurog1:nlsEOS)* generated in the laboratory of J.B. Embryos were obtained through natural crosses, staged according to [16] and processed up to imaging as described previously using either the Leica SP8 microscope [3] or the spinning disc microscope [34]. They were imaged using a dorsal view, and the imaged field included the forebrain and olfactory placodal cells, with some differences depending on the position of the embryo in its agarose mold.

### Ellipsoid definition and parametrisation

In order to define an ellipsoid from a point cloud, we decided to re-implement the FitEllipsoid method [18], originally developed in Java as an Icy plugin [10], and adapt it in Python. This method was initially designed to perform supervised segmentation of cell nuclei in 3D.

The principle is that a cell nucleus has an ellipsoidal shape, the volume of which can be approximated by a point cloud correctly distributed across its surface. Unlike other ellipsoid fitting methods such as [25], this approach guarantees that the fitted surface is a proper, non-degenerate ellipsoid, excluding the possibility of fitting other types of quadrics.

### Implicit representation

An ellipsoid in ℝ^3^ can be described by the quadratic form:

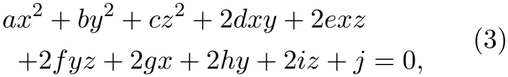

where **x** = (*x, y, z*) are the spatial coordinates and *θ* = (*a, b, c, d, e, f, g, h, i, j*) are the unknown real coefficients of the ellipsoid.

The ellipsoid can be algebraically represented by the quadratic equation:

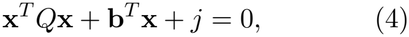

where **x**^*T*^ denotes the transpose of **x** and *Q* is a real symmetric positive-definite matrix defining the shape and orientation of the ellipsoid:

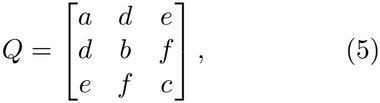

**b** = (*g, h, i*)^*T*^ is a translation vector and *j* is a scalar.

### Minimum number of points

The minimum number of 3D points required to define an ellipsoid is:

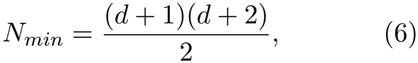

where d is the dimension. For *d* = 3, we obtain *N*_*min*_ = 10 since the ellipsoid equation contains 10 unknowns. However, by imposing a normalization constraint (*Trace*(*Q*) = *a*+*b*+ *c* = 1), the number of unknowns is reduced to 9. In practice, ensuring a well-distributed set of points and robustness to noise requires more than 9 points.

### Ellipsoid fitting via optimization

#### Geometric approach and its limitations

The goal is to **minimize the distance** between an ellipsoid and a given set of N points 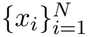 selected manually by the user. A straightforward approach is to minimize the sum of squared Euclidean distances from each point to the surface of the ellipsoid:

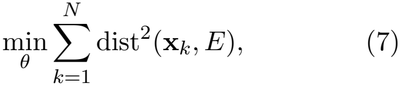

where dist(**x**_*k*_, *E*) is the Euclidean distance between the point **x**_*k*_ and the ellipsoid *E*.

However, this is a highly **non-convex optimization problem**, computationally expensive and difficult to solve efficiently.

#### Algebraic reformulation

To overcome these difficulties, one proposed solution [18] involves an **algebraic approach**, where the ellipsoid is implicitly defined by the quadratic equation:

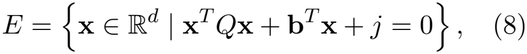

where:

- *Q* ∈ ℝ^*d×d*^ is a real symmetric positive-definite matrix,
- **b** ∈ ℝ^*d*^ is a vector,
- *j* ∈ ℝ is a scalar.

Instead of minimizing the Euclidean distance, we minimize the squared algebraic residuals:

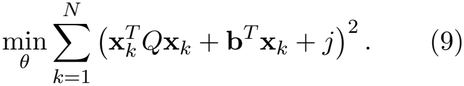

This turns the problem into a **quadratic least-squares minimization**, which is convex and computationally efficient.

#### Constraints and Well-Posedness

To ensure a well-posed problem and avoid trivial solutions, we impose the following constraints:

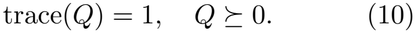

- The **trace normalization** constraint ensures scale invariance and prevents the degenerate solution *Q* = 0.
- The **positive semi-definiteness** constraint *Q* ⪰ 0 ensures that the solution represents a valid ellipsoid rather than a general quadric surface.

This can be efficiently solved using numerical techniques such as projection-based iterative solvers.

### The algorithm steps

#### Preprocessing: normalization of points

To ensure numerical stability, the input points are first **centred and normalized**:

1. Compute the **center of mass** of the points:

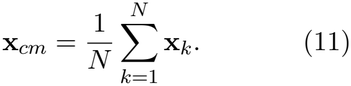
2. Center the points by subtracting **x**_*cm*_:

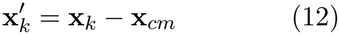
3. Compute the **covariance matrix** Σ of the centered points:

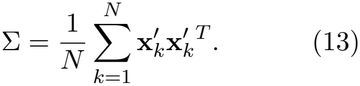
4. Perform the **eigendecomposition** of Σ:

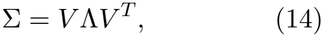

where *V* is the orthogonal matrix of eigenvectors and Λ is the diagonal matrix of eigenvalues (all real).
5. Compute the **whitening transformation** matrix *P* as:

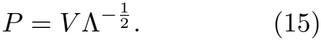

This transformation ensures that the normalized points have unit variance along all axes.
6. **Normalize** the centred points as follows:

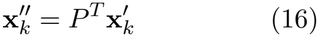

#### Construction of the Gram matrixK

The **Gram matrix** *K* is constructed from the quadratic feature representation of the normalized points:

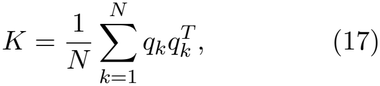

where q_*k*_ is the quadratic feature vector associated with each transformed point 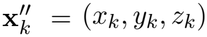:

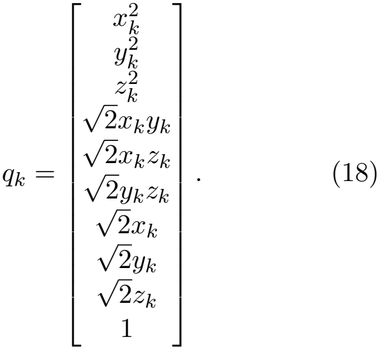

This representation ensures that *K* encodes the second-order spatial relationships between points.

The matrix *K* serves as an initial estimate of the quadratic form *Q*. Since the least-squares problem minimizes the squared residual:

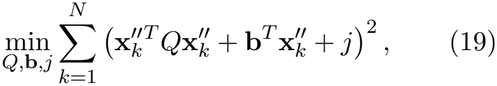

it can be rewritten in a matrix form as:

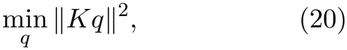

where q is the vectorized form of (*Q*, ***b***, *j*). The Douglas-Rachford algorithm (see [5]) is used to solve this minimization iteratively while satisfying the constraints.

#### Douglas-Rachford iterative scheme

The Douglas-Rachford algorithm is a **proximal splitting method** used to solve optimization problems involving constraints on multiple convex sets. In our case, we seek to find a matrix *Q* that minimizes the least-squares objective while satisfying the constraints:

- *Q* must be **real positive semi-definite** (*Q* ⪰ 0).
- *Q* must satisfy the **trace normalization constraint** (trace(*Q*) = 1).

Since directly projecting onto the intersection of these two sets is difficult, Douglas-Rachford alternates projections onto each individual set while iteratively refining the estimate of *Q*. The iteration follows:

1. Compute an intermediate estimate of *Q* from the least-squares minimization (related to the Gram matrix *K*).
2. Project onto the space of positive semi-definite matrices.
3. Project onto the trace normalization constraint (projection onto the simplex in eigenvalue space).
4. Repeat until it converges.

This procedure ensures that the final *Q* satisfies both constraints while remaining close to the least-squares solution.

#### Projection onto the feasible set

To enforce both constraints, we perform **two successive projections** in each Douglas-Rachford iteration:

**Step 1: Projection onto the positive semi-definite cone** Since *Q* must be positive semi-definite, we perform an eigenvalue decomposition:

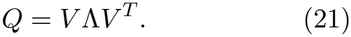

Negative eigenvalues are replaced by zero:

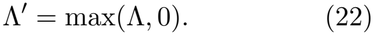

The updated matrix is reconstructed as:

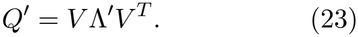

**Step 2: Projection onto the normalization constraint of the trace** The trace of *Q* must be equal to 1. Since *Q* is symmetric, this corresponds to normalizing its eigenvalues.

We project Λ′ onto the unit simplex (see [9]):

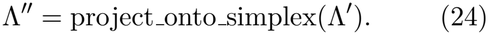

The final projected matrix is then given by:

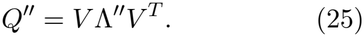

These two projections are alternated iteratively within the Douglas-Rachford scheme to ensure convergence to a feasible solution.

#### Post-processing: denormalization and parameter extraction

At the end of the optimization process, the vector q obtained from the Douglas-Rachford algorithm encodes the implicit equation of the ellipsoid in the normalized coordinate system. From this vector, the parameters of the ellipsoid can be extracted as follows:

- The 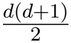 first components of *q* give the components of the **symmetric matrix** *Q*.
- The **linear term** b is extracted from the *d* penultimate elements of *q*.
- *j* corresponds to the last term of *q*.

Since the optimization was performed in the normalized space, the final parameters must be mapped back to the original coordinate system using the inverse of the whitening transformation *P*. The transformation follows:

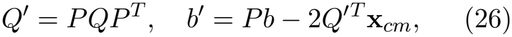

where:

- *Q*′ and *b*′ are the recovered parameters in the original space.
- *P* is the transformation matrix applied during normalization.
- **x**_*cm*_ is the center of mass of the original points.

### Computation of the orthonormal frame

Once the ellipsoid parameters are estimated, the origin and basis vectors of the orthonormal frame can be extracted. The origin is directly determined as the centroid of the fitted ellipsoid, computed from the quadratic form parameters as:

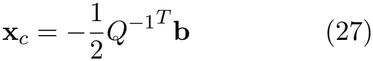

where *Q* is the symmetric matrix defining the ellipsoid shape, and *b* is the translation vector. Since the points were normalized during preprocessing, the final centroid is obtained by reintroducing the original center of mass:

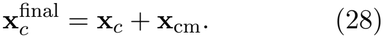

To define the orientation of the frame, we first sort the eigenvectors of the matrix *Q* by increasing eigenvalues, ensuring that the principal axis (associated to the largest eigenvalue) is consistently assigned. The anterior point (A) is then used to orient 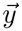 along the major axis, ensuring it points towards A by checking the sign of 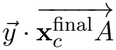.

The dorsal point (D) helps distinguish between the two remaining eigenvectors by selecting the one best aligned with D as 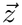 also by checking the sign of 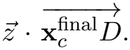. The last vector 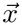 is then computed as the cross-product of 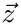 and 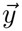, ensuring an orthonormal and right-handed coordinate system.

### Correction of 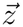 deviation (optional)

After numerous tests and back-and-forth interactions with biologists, we found that even though the ellipsoid fits the point cloud perfectly, the orientation of 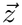 may not be meaningful from a biological perspective. In our case, 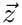 is expected to locate in the anteroposterior (AP) plane and point towards the dorsal direction, but it occasionally deviates slightly from this, which can have implications for cell positioning.

If the user considers the computed orientation unsatisfactory, it can be manually refined after fitting the ellipsoid. The user simply needs to place a few points (e.g., three or four) along the dorsal region of the embryo, ideally aligned with the AP axis. These points help define the correct orientation of the dorsal direction.

From these user-defined points, we compute the plane that:

- contains both the origin *O* and the anterior vector 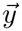,
- and best approximates the spatial distribution of the dorsal points, i.e. which minimizes the mean orthogonal distance of the points to the plane.

The current 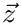 vector is then reprojected onto this plane, and a new orthonormal direct frame is reconstructed, with 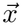 deduced from the cross product 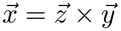.

The mathematical steps of this correction are detailed below.

Let O ∈ ℝ^3^ be the origin, 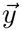 the anterior unit vector, 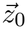 the initial dorsal vector to correct, and 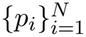 the dorsal points placed by the user.

We aim to find the plane Π containing *O* and 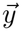 that best fits the set of points. Any such plane can be defined by 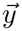 and a direction 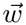 orthogonal to 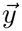:

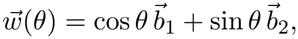

where 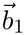 is the projection of 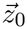 onto the plane orthogonal to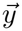, and 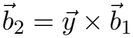.

For each angle *θ* ∈ [0, 2π), we compute the normal vector of the candidate plane:

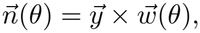

and select the angle *θ*^*∗*^ minimizing the mean orthogonal distance from the points to the plane:

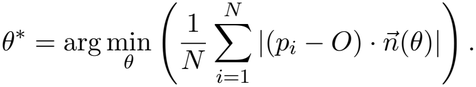

We then project 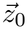 onto the optimal plane span 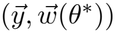 using least squares:

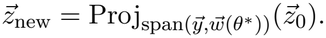

Finally, we normalize 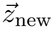 and compute the new right-handed orthonormal basis:

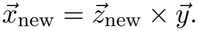

### Correction of 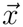 orientation (optional)

Depending on the microscope, some systems acquire 3D image sequences starting with the last *z*-slice, which is equivalent to reversing the order along the *z*-axis. In some cases, this results in inverted geometry, where the left and right sides are reversed (for example, the left placode appears on the right).

To ensure consistency across imaging modalities, we provide the user with an option in the plugin to invert the *x*-axis by applying the transformation 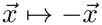. This allows the coordinate system to remain anatomically coherent regardless of acquisition conventions.

### Validation: sensitivity analysis

To evaluate the robustness of our ellipsoid fitting method, we conducted a **sensitivity analysis** using first controlled perturbations of the manually placed points considered as a gold standard. This analysis aims to assess the stability of the estimated ellipsoid parameters under different levels of noise. By applying these different noise levels, we simulate the error made by a user manually placing points in the image.

Secondly, we evaluate the influence of the number of points placed on the sensitivity to applied noise in order to estimate the minimum number of points required for robust fitting of an ellipsoid.

#### Perturbation model

To simulate realistic variations in the placement of points, we apply **truncated Gaussian noise** to the input points in the XY planes, since this is where users are asked to place the points. This ensures that the perturbations remain within a defined range, thereby preventing the occurrence of extreme outliers.

In the test image, we estimated that a well-trained expert with a perfect understanding of the embryo’s organization would not have a placement error exceeding 1.5 µm in XY plane.

The error noise is generated as follows:

1. **Truncated Gaussian Distribution**: Given a desired maximum *error*_*noise*_, perturbations are drawn from a Gaussian distribution centered at zero but truncated to lie within [− *error*_*noise*_, *error*_*noise*_], with 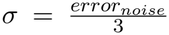. This prevents unrealistic displacements.
2. **Randomized Direction**: A random direction is chosen uniformly from a circular distribution around the original point. Specifically:

- An angle *θ* is drawn from a uniform distribution over [0, 2π].
- The displacement magnitude is sampled from the truncated Gaussian distribution.
- The perturbed point is then moved by this magnitude in the chosen direction, ensuring an unbiased perturbation pattern.

#### First Monte-Carlo simulations

For each noise level, we perform **10 000 independent trials**, each involving:

1. Adding truncated Gaussian noise to the original point set.
2. Fitting an ellipsoid to the perturbed points using the proposed method.
3. Extracting key parameters (centroid, semi-axes lengths, and orientations).

The process is repeated for several increasing levels of noise in order to assess the performance of the method across a range of disturbance intensities.

#### Second Monte-Carlo simulations

To evaluate the influence of the number of points, we conduct **100 independent trials** by randomly selecting **between 15% and 100% of the total points** (10 different points number in total). This approach mitigates selection bias. For each trial, we then apply the same placement noise levels as in the previous experiment and perform an **additional 100 independent trials** (4 different placement noise in total).

Finally, this represents 4_*placement noise*_ × 100_*trials*_ × 10_*pointsnumber*_ × 100_*trials*_ = 400000 simulations, enabling a robust and reliable assessment of the impact of the number of points for different levels of placement error.

#### Evaluation metrics

The robustness of the ellipsoid fitting method is assessed using the following quantitative measures:

1. **Centroid displacement**: Measures how much the fitted ellipsoid center deviates from the reference centroid.
2. **Semi-axis length variation**: Evaluates changes in ellipsoid shape. Though, the axis length does not affect the final result, as we are interested in the axis orientation and the centre position.
3. **Principal axis angular deviation**: Quantifies misalignment in orientation due to perturbations.

Furthermore, a specific nucleus centroid is selected within the left olfactory epithelium. Its coordinates are then expressed in the reference frame and compared to those in the perturbed frames, allowing us to compute the displacement distance of the point after introducing noise.

#### Drosophila dataset

The Fluo-N3DL-DRO dataset was obtained from the Cell Tracking Challenge [20]. The two embryo images were originally acquired using a SiMView light-sheet microscope with a 16×/0.8 water-immersion objective, with a voxel size of 0.406 × 0.406 × 2.03 *µ*m and a temporal sampling interval of 30 s [4]. Embryo 01 and 02 were analyzed at time point t049.

## Acknowledgements & Funding

We thank members of the J.B lab, Dr. Gaëlle Letort and Dr. François Payre for advice and comments on the manuscript. Research reported in this publication was supported by the Ministère de la Recherche and the Agence Nationale de la Recherche (ANR), with ANR ZOORRO. It has received financial support from the CNRS through the MITI interdisciplinary programs.

## Author contributions

J.B conceived the study and provided overall supervision of the study. C.C with the help of D.S and V.D developed the plugin. V.D, A.P and P.D performed embryos crosses. C.C and V.D acquired imaging data. C.R, V.D, J.B, C.C, C.R and D.S. analyzed and interpreted the data. D.S and C.R provided additional supervision. J.B, C.C, V.D, D.S, wrote the paper. All authors reviewed, contributed to and approved the paper.

## Data availability

The data used for the experiments are not freely available.

## Code availability

The source code is freely available at: https://github.com/koopa31/napari-ImaRef

The official Napari webpage of the plugin is available at : https://www.napari-hub.org/plugins/napari-ImaRef

An online documentation is available at : https://ImaRef-doc.readthedocs.io/en/latest/

## Supplementary Figures

**Supplementary Figure 1:**
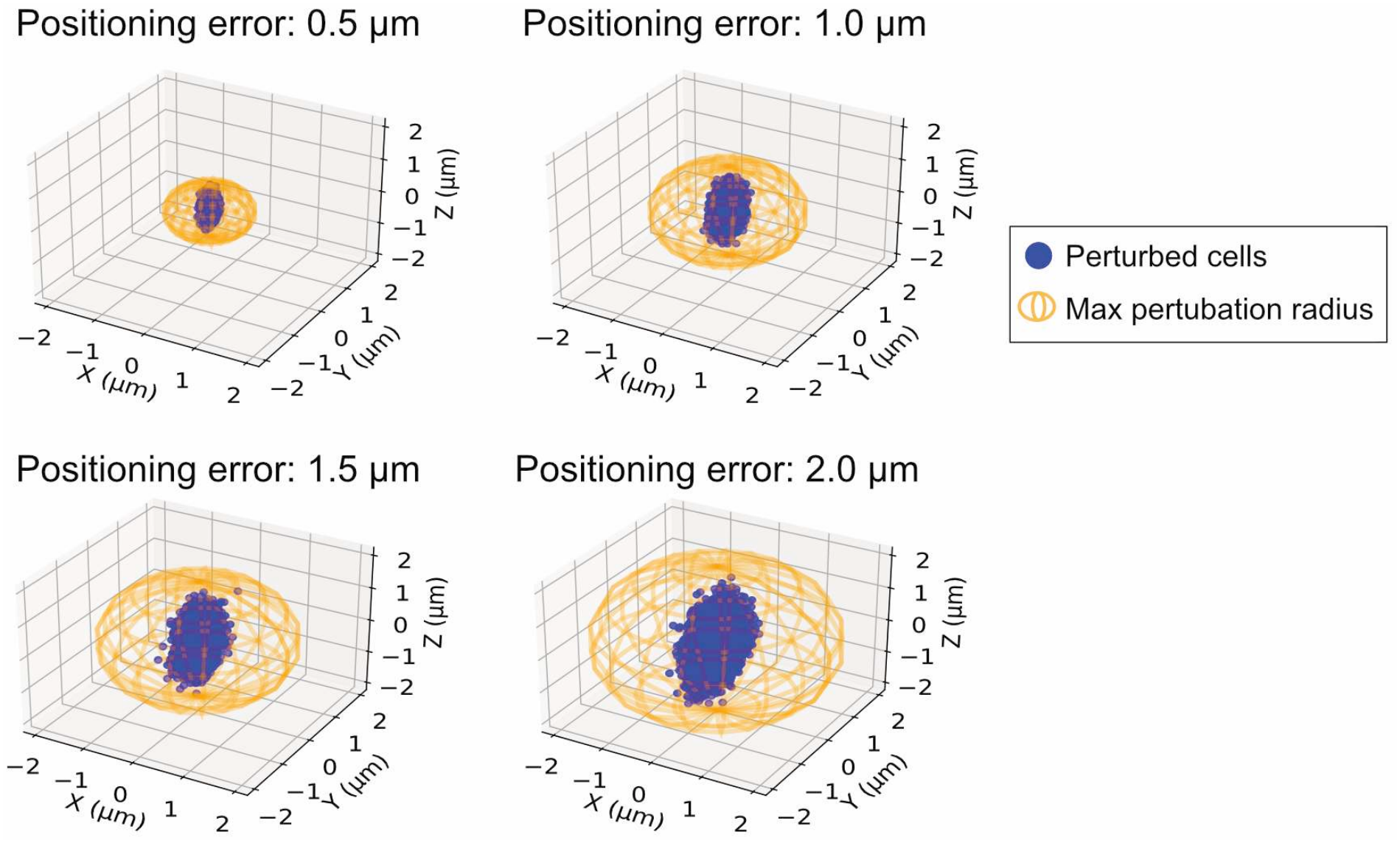
Positioning variability of a cell centroid as a function of ellipsoid fitting placement error. The yellow spheres represent the smallest enclosing sphere for all displacements of the original reference centroid (red) when perturbed by different levels of placement error. Blue dots correspond to the perturbed positions while the red reference point is at the center of the sphere.

**Supplementary Figure 2:**
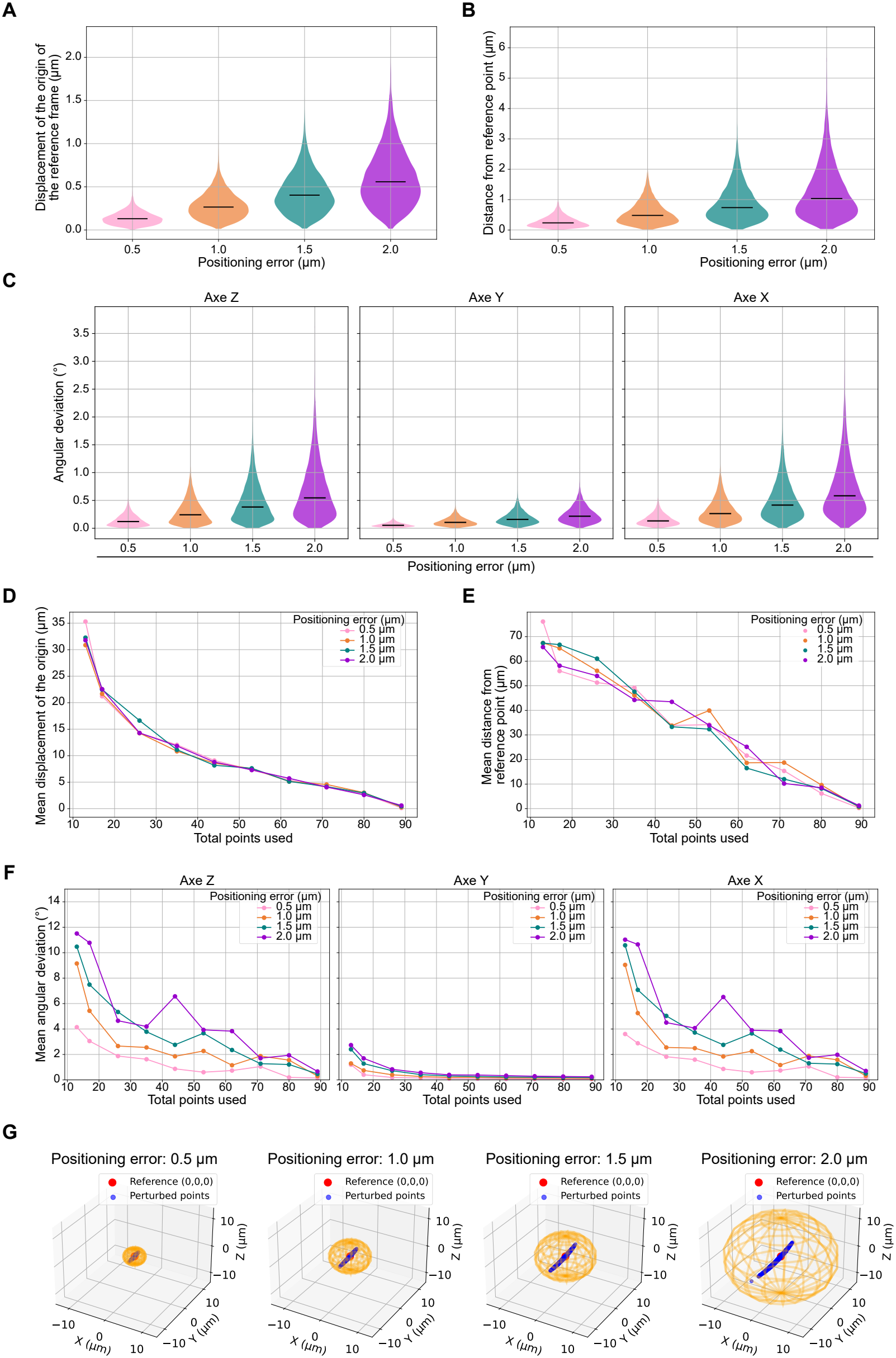
Impact of placement noise and number of placed points on the robustness of the method without 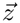-orientation correction. The figure reports the effects of omitting 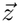-orientation correction after ellipsoid fitting on: (i) the angular deviation of the *Z* and *X* axes (in °), and (ii) the perturbation of the estimated cell centroid position (in *µ*m).

## References

[1] R Aguillon, P Blader, and Julie Batut. Patterning, morphogenesis, and neurogenesis of zebrafish cranial sensory placodes. In Methods in Cell Biology, volume 134, pages 33–67. Elsevier, 2016.

[2] Raphaël Aguillon, Julie Batut, Arul Subramanian, Romain Madelaine, Pascale Dufourcq, Thomas F Schilling, and Patrick Blader. Cell-type heterogeneity in the early zebrafish olfactory epithelium is generated from progenitors within preplacodal ectoderm. Elife, 7:e32041, 2018.

[3] Raphaël Aguillon, Romain Madelaine, Marion Aguirrebengoa, Harendra Guturu, Sandra Link, Pascale Dufourcq, Virginie Lecaudey, Gill Bejerano, Patrick Blader, and Julie Batut. Morphogenesis is transcriptionally coupled to neurogenesis during peripheral olfactory organ development. Development, 147(24):dev192971, 2020.

[4] Fernando Amat, William Lemon, Daniel P. Mossing, Katie McDole, Yinan Wan, Kristin Branson, Eugene W. Myers, and Philipp J. Keller. Fast, accurate reconstruction of cell lineages from large-scale fluorescence microscopy data. Nature Methods, 11:951–958, 2014.

[5] Francisco J Aragón Artacho, Rubén Campoy, and Matthew K Tam. The douglas– rachford algorithm for convex and nonconvex feasibility problems. Mathematical Methods of Operations Research, 91:201–240, 2020.

[6] Guha Balakrishnan, Amy Zhao, Mert R Sabuncu, John Guttag, and Adrian V Dalca. Voxelmorph: a learning framework for deformable medical image registration. IEEE transactions on medical imaging, 38(8):1788–1800, 2019.

[7] Matthias Blanc, Giovanni Dalmasso, Frederic Udina, and Cristina Pujades. A dynamic and expandable digital 3datlas maker for monitoring the temporal changes in tissue growth during hindbrain morphogenesis. Elife, 11:e78300, 2022.

[8] Chi-Li Chiu, Nathan Clack, et al. Napari: a python multi-dimensional image viewer platform for the research community. Microscopy and Microanalysis, 28(S1):1576–1577, 2022.

[9] Laurent Condat. Fast projection onto the simplex and the l 1 ball. Mathematical Programming, 158(1):575–585, 2016.

[10] Fabrice De Chaumont, Stéphane Dallongeville, Nicolas Chenouard, Nicolas Hervé, Sorin Pop, Thomas Provoost, Vannary Meas-Yedid, Praveen Pankajakshan, Timothée Lecomte, Yoann Le Montagner, et al. Icy: an open bioimage informatics platform for extended reproducible research. Nature methods, 9(7):690–696, 2012.

[11] Akshit J Dhruv, Reema Patel, and Nishant Doshi. Python: the most advanced programming language for computer science applications. Science and Technology Publications, Lda, pages 292–299, 2021.

[12] Petra Haas and Darren Gilmour. Chemokine signaling mediates self-organizing tissue migration in the zebrafish lateral line. Developmental cell, 10(5):673–680, 2006.

[13] Muzlifah Haniffa, Deanne Taylor, Sten Linnarsson, Bruce J Aronow, Gary D Bader, Roger A Barker, Pablo G Camara, J Gray Camp, Alain Chédotal, Andrew Copp, et al. A roadmap for the human developmental cell atlas. Nature, 597(7875):196–205, 2021.

[14] Alexandr A Kalinin, Anne E Carpenter, Shantanu Singh, and Matthew J O’Meara. cubic: Cuda-accelerated 3d bioimage computing. In 2025 IEEE/CVF International Conference on Computer Vision Workshops (ICCVW), pages 5831–5840. IEEE, 2025.

[15] Justin W Kenney, Patrick E Steadman, Olivia Young, Meng Ting Shi, Maris Polanco, Saba Dubaishi, Kristopher Covert, Thomas Mueller, and Paul W Frankland. A 3d adult zebrafish brain atlas (azba) for the digital age. Elife, 10:e69988, 2021.

[16] Charles B Kimmel, William W Ballard, Seth R Kimmel, Bonnie Ullmann, and Thomas F Schilling. Stages of embryonic development of the zebrafish. Developmental dynamics, 203(3):253–310, 1995.

[17] Brian A Kinney, Arwa Al Anber, Richard H Row, Yu-Jung Tseng, Maxwell D Weidmann, Holger Knaut, and Benjamin L Martin. Sox2 and canonical wnt signaling interact to activate a developmental checkpoint coordinating morphogenesis with mesoderm fate acquisition. Cell Reports, 33(4), 2020.

[18] Bastien Kovac, Jérôme Fehrenbach, Ludivine Guillaume, and Pierre Weiss. Fitellipsoid: a fast supervised ellipsoid segmentation plugin. BMC bioinformatics, 20:1–8, 2019.

[19] Caroline Malin-Mayor, Peter Hirsch, Leo Guignard, Katie McDole, Yinan Wan, William C Lemon, Dagmar Kainmueller, Philipp J Keller, Stephan Preibisch, and Jan Funke. Automated reconstruction of whole-embryo cell lineages by learning from sparse annotations. Nature biotechnology, 41(1):44–49, 2023.

[20] Martin Maška, Vladimír Ulman, Pablo Delgado-Rodriguez, et al. The cell tracking challenge: 10 years of objective benchmarking. Nature Methods, 20:1010–1020, 2023.

[21] Nobuhiko Miyasaka, Adrian A Wanner, Jun Li, Julia Mack-Bucher, Christel Genoud, Yoshihiro Yoshihara, and Rainer W Friedrich. Functional development of the olfactory system in zebrafish. Mechanisms of development, 130(6-8):336–346, 2013.

[22] Lila Neahring and Jennifer A Zallen. Three-dimensional rosettes in epithelial formation. Cells & Development, page 204022, 2025.

[23] Marius Pachitariu, Michael Rariden, and Carsen Stringer. Cellpose-sam: superhuman generalization for cellular segmentation. BioRxiv, pages 2025–04, 2025.

[24] Xiaojie Qiu, Daniel Y Zhu, Yifan Lu, Jiajun Yao, Zehua Jing, Kyung Hoi Min, Mengnan Cheng, Hailin Pan, Lulu Zuo, Samuel King, et al. Spatiotemporal modeling of molecular holograms. Cell, 187(26):7351–7373, 2024.

[25] Amit Reza and Anand S Sengupta. Least square ellipsoid fitting using iterative orthogonal transformations. Applied Mathematics and Computation, 314:349–359, 2017.

[26] Srijit Seal, Maria-Anna Trapotsi, Ola Spjuth, Shantanu Singh, Jordi Carreras-Puigvert, Nigel Greene, Andreas Bender, and Anne E Carpenter. Cell painting: a decade of discovery and innovation in cellular imaging. Nature methods, 22(2):254–268, 2025.

[27] Kaicong Sun and Sven Simon. Fdrn: A fast deformable registration network for medical images. Medical Physics, 48(10):6453–6463, 2021.

[28] Pénélope Tignard, Karen Pottin, Audrey Geeverding, Mohamed Doulazmi, Mélody Cabrera, Coralie Fouquet, Mathilde Liffran, Jonathan Fouchard, Marion Rosello, Shahad Albadri, et al. Basement membranes are crucial for proper olfactory placode shape, position and boundary with the brain, and for olfactory axon development. eLife, 12:RP92004, 2024.

[29] Stefan Van der Walt, Johannes L Schönberger, Juan Nunez-Iglesias, François Boulogne, Joshua D Warner, Neil Yager, Emmanuelle Gouillart, and Tony Yu. scikit-image: image processing in python. PeerJ, 2:e453, 2014.

[30] Yinan Wan, Katie McDole, and Philipp J Keller. Light-sheet microscopy and its potential for understanding developmental processes. Annual review of cell and developmental biology, 35(1):655–681, 2019.

[31] Quanxin Wang, Song-Lin Ding, Yang Li, Josh Royall, David Feng, Phil Lesnar, Nile Graddis, Maitham Naeemi, Benjamin Facer, Anh Ho, et al. The allen mouse brain common coordinate framework: a 3d reference atlas. Cell, 181(4):936–953, 2020.

[32] Shaohe Wang, Kazue Matsumoto, Samantha R Lish, Alexander X Cartagena-Rivera, and Kenneth M Yamada. Budding epithelial morphogenesis driven by cell-matrix versus cell-cell adhesion. Cell, 184(14):3702–3716, 2021.

[33] Shota Y Yoshida, Katsuhiko Matsumoto, Satoshi Takagi, Fukuaki L Kinoshita, Katsunari Yamashita, Daichi Shigeta, Yoshichika Yoshioka, Tetsuo Ushiku, Eiichi Morii, Etsuo A Susaki, et al. Wholeorgan and whole-body 3d atlases enable cellome-wide profiling. Cell, 189(6):1836–1853, 2026.

[34] Marie Zilliox, Gaëlle Letort, David Sanchez, Christian Rouviere, Pascale Dufourcq, Frédérique Gaits-Iacovoni, Anne Pizzoccaro, Violaine Roussier-Michon, Patrick Blader, and Julie Batut. Local activation of cxcl12a signaling controls olfactory placode morphogenesis in zebrafish embryos. Iscience, 28(9), 2025.

